# World records, individual power laws and the speed–endurance trade-off in running

**DOI:** 10.64898/2026.12.09.772659

**Authors:** Axel Finke

## Abstract

Running world records are typically set by different athletes at different distances. This suggests a speed–endurance trade-off. Such a trade-off could explain why the distance–velocity curve of world records is bent on logarithmic axes even though individual athletes are well described by power laws, which are straight lines on these axes. To test this explanation, we model world records as the upper envelope of individual power laws. This envelope reproduces the bend, fits world records from 200 m to the marathon well and quantifies the speed–endurance trade-off. Its implied power laws predict the remaining personal records of world-record holders within about 3 % and correlate (0.95–0.96) with power laws fitted to these personal records. Our findings bear on a scientific debate about the critical-power paradigm in exercise physiology. This paradigm claims that there exists a threshold velocity, called “critical speed” (CS), such that velocities < CS can be sustained disproportionately longer than velocities > CS. The paradigm’s proponents reject the power-law model because it implies no such threshold exists. They present the bend in world records as evidence against it. Our work refutes this argument: with a speed–endurance trade-off among world-record holders, individual power laws are indeed consistent with world records.

## 1 Introduction

### 1.1 Statistical modelling of running performance

For fitness assessment, performance prediction and race strategy planning (e.g., pacing), runners need to know what highest possible average velocity they can run over different distances (or, equivalently, durations). This is known as their *distance–velocity* (or *duration–velocity*) relationship and can be visualised as a strictly decreasing curve of velocity in distance (or duration).

This relationship is unknown and must be learned from previous performances. Unfortunately, suitable data are typically sparse. Firstly, only performances that were *maximal* efforts (i.e., in which the runner was sufficiently rested at the start and attempted to achieve the best possible performance) should be used. This rules out most training runs. Secondly, a runner may wish to predict performance over a distance which they have not attempted before (e.g., pacing one’s first marathon). Thirdly, fitness changes over time (e.g., with age or due to changes in training regimen). Thus, only more recent performances may be suitably informative about the current distance–velocity (or duration–velocity) relationship.

Due to this data sparsity, a good statistical model is indispensable. Such a model needs to be able to extrapolate beyond the distances (or durations) to which it is fitted and be determined by only a small number of parameters.

### 1.2 Power-law models and the bend in world records

A commonly used, simple model for these relationships is the *power-law* model (see Blythe and Király, 2016, and references therein) which says that the velocity is a power of distance (or of duration). The model has only two parameters: a *speed* parameter and an *endurance* parameter. The power-law model was originally developed for modelling world records *across* athletes (and even horses) (Kennelly, 1906) and has since become the standard model for such data (Lietzke, 1954; Henry, 1955; Riegel, 1977, 1981; Katz and Katz, 1999).

On logarithmic axes, the power-law model implies that the relationship between distance (or duration) and velocity is a straight line. For individual athletes, as illustrated in Figure 1a, this linearity is typically consistent with the data (Blythe and Király, 2016; Drake et al., 2024). The power law’s shape is also consistent with rules of thumb for fitness assessment and performance prediction that athletes and coaches have used for decades (Drake et al., 2025). However, world records from 200 m up to the marathon are bent on logarithmic axes. Thus, a single power law does not fit world records well (Figure 1b).

**Figure 1.**
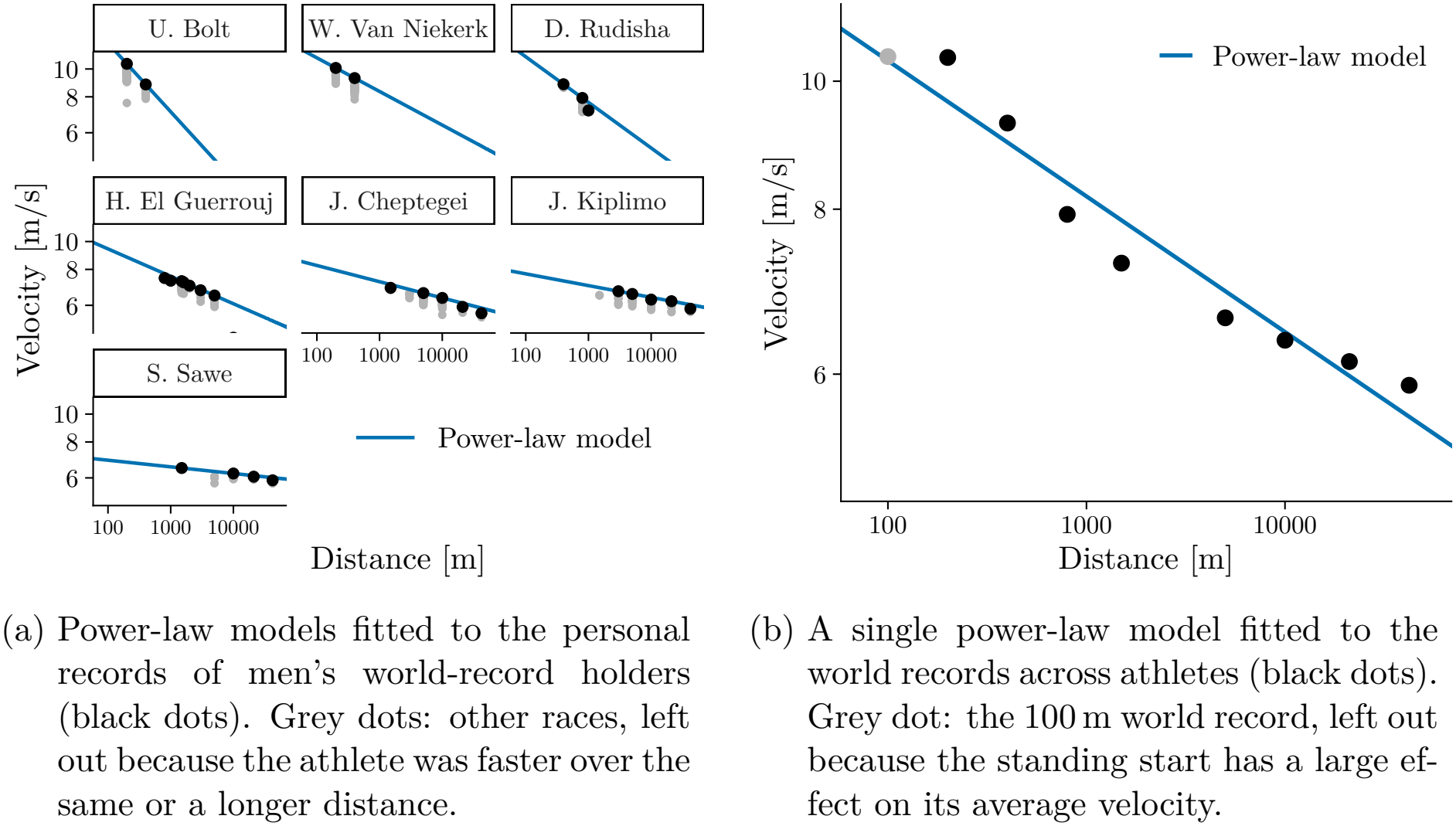
Within athletes (personal records), the power law is consistent with the data; across athletes (world records), the power law is not bent enough. Men’s data; women’s are in Appendix D.

### 1.3 Critical-power debate

The poor fit of a single power law to world records has become central to a scientific debate about the *critical-power* paradigm (Jones and Vanhatalo, 2017; Jones et al., 2019). This paradigm is influential in exercise physiology as can be seen by the fact that it is formally taught to sports science students in university curricula in several countries (Anglia Ruskin University, 2025; Texas A&M University-San Antonio, 2026; Western University, 2025; University of Utah, 2025). It claims that there exists a threshold velocity, termed *critical speed* (CS) which is such that velocities above CS lead to exhaustion disproportionately more rapidly than those below CS (Poole et al., 2016; Craig et al., 2019). The paradigm’s proponents criticise the power-law model because it implies that no such threshold exists (Burnley and Jones, 2018). They have recently presented the poor fit of a single power law to world records *across* athletes as evidence against power laws *within* individual athletes (Black et al., 2026).

However, as already pointed out in Blythe and Király (2016), the shape of the curve through world records need not be the same as the shape of the individual world record holders’ curves. More precisely, world records over different distances are typically set by different athletes. And if these have individual power laws with different speed and endurance parameters, i.e., if there exists a speed–endurance trade-off, then the overall world-record curve need not be a power law.

### 1.4 Contributions

We test whether a speed–endurance trade-off across athletes can explain the bend in world records. To that end, we model world records as the upper envelope of world-record holders’ individual power laws, i.e., as the curve that these individual power laws touch but never exceed.

1. **Power-law envelope with a speed–endurance trade-off**. We propose a four-parameter family of individual power laws whose upper envelope models the world records. It assumes that speed falls and endurance rises with the distance at which the athlete holds the world record (except below around 22 m).
2. **Explanation of the bend in world records**. We show that the envelope is bent and fits the world records from the 200 m to the marathon. In particular, it quantifies the speed–endurance trade-off based on only the world records.
3. **Individual power laws are consistent with world records**. Our model’s implied individual power laws predict the other personal records of the world-record holders, which the model has not seen, within about 3 %. Their parameters correlate (0.95–0.96) with those of power laws fitted directly to these personal records.

To keep this work short, we illustrate some of the results on the men’s world records as already done in Figure 1. The corresponding figures for women’s world records are qualitatively similar and therefore deferred to Appendix D. We made this choice for the sake of clarity: the men have a larger number of personal records in our data set. However, we note that the errors of all individual curves are larger for men than for women, so the choice does not flatter our model.

### 1.5 Related work

That the shape of world records reflects differences between the athletes who hold them has been pointed out at least as far back as Blythe and Király (2016), who also scored runners’ balance between speed and endurance. A similar observation was made by Yinger (2026) who recently derived several envelope models for world records. The two most relevant models for comparison with our work are: (i) The *inverse hyperbolic cosecant (IHC)* envelope. This model best fits world records in Yinger (2026). However, as we show, the individual curves implied by this model are not power laws. Indeed, they are not even guaranteed to be monotonically decreasing. Therefore, according to this model, some athletes could run a marathon faster than a half marathon. (ii) The *Log2* envelope. This model is not fitted to world records in Yinger (2026). It is included here because it does imply individual power laws (like ours). However, when fitted to world records, it is a lower envelope of such power laws, not an upper one. Therefore, according to this model, athletes could run faster than world-record speeds over a wide range of distances. Importantly, Yinger (2026) does not validate the individual curves implied by such envelopes (fitted to world records) on the athletes’ other personal records.

## 2 Power-law envelope

### 2.1 Power-law model

The *power-law* model says that the *duration–velocity* relationship, the highest average velocity *V* = *V* (*T* ) [m/s] sustainable over duration *T >* 0 [s], is *V* (*T* ) = *ST*^*E−*1^, where

- *S >* 0 is called the *speed* parameter because it can be interpreted as the velocity sustainable over one time unit (here: one second);
- *E ∈* (0, 1) is called the *endurance* parameter because it governs how much of that one-second velocity can be sustained over a longer duration. For instance, doubling the running duration requires reducing the velocity by a factor of 2^*E−*1^ *<* 1.

Equivalently, the model implies a *distance–velocity* relationship, i.e., the highest average velocity *V* = *V* (*D*) [m/s] sustainable over some distance *D* [m]:

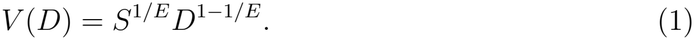

### 2.2 Envelope model

Following Yinger (2026), we model world records as the envelope of a family of individual curves, here power laws. We assume that each athlete follows a power law (1), with their own speed and endurance parameters *S*_*λ*_ and *E*_*λ*_ that trade off across athletes. A *specialisation* parameter *λ >* 0 places the athlete on this trade-off. At each distance, the world record is held by the athlete whose power law is fastest there. The world records are therefore the upper envelope of all these power laws (Figure 2),

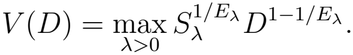

**Figure 2.**
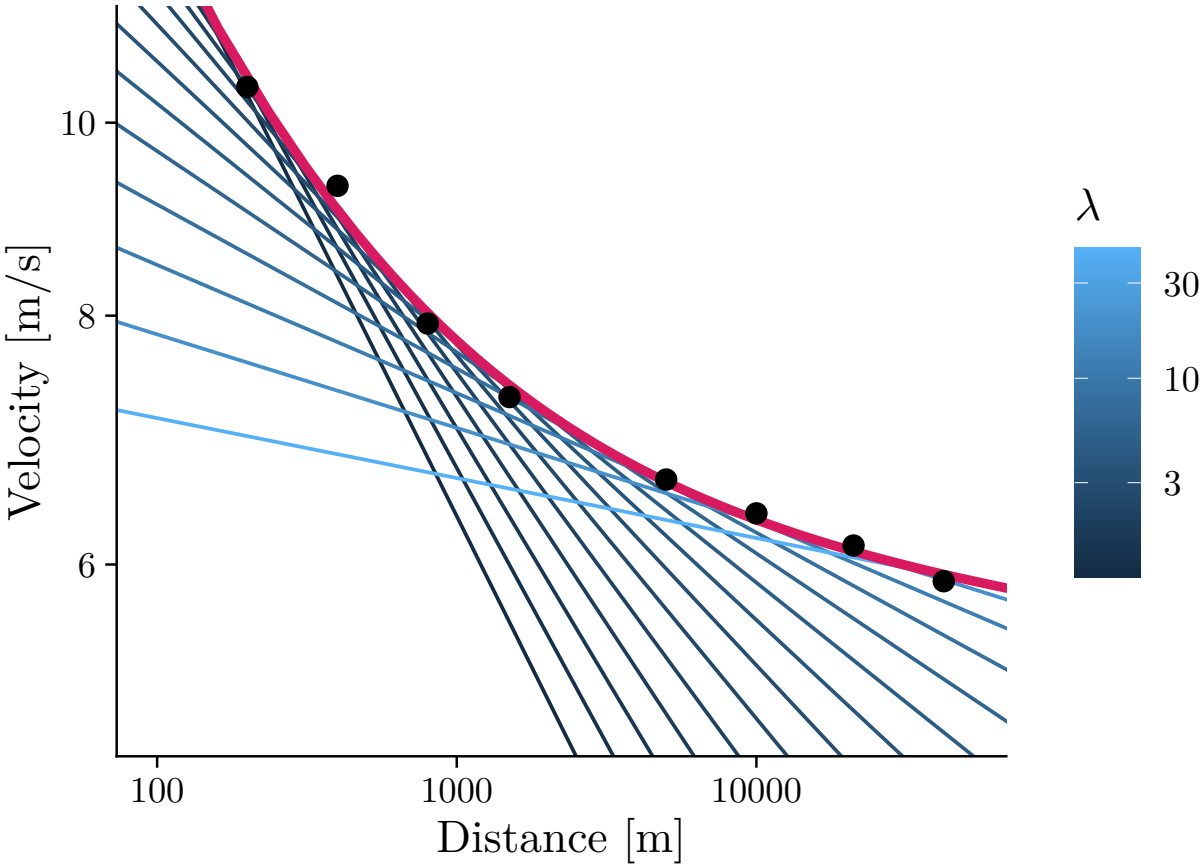
Men’s world records (black dots) and our upper envelope (red) of power laws of athletes with different specialisation *λ* (blue; lighter: less speed, more endurance). The envelope touches each power law at one distance and is more bent than any of them. Women: Appendix D.

To specify *S*_*λ*_ and *E*_*λ*_, we use a four-parameter family which is detailed in Appendix A. For any *λ >* 0, this family imposes bounds on the endurance parameter: 0 *< E*_0_ *< E*_*λ*_ *< E*_*∞*_ *<* 1 (the limits of *E*_*λ*_ as *λ →* 0 and *λ → ∞*).

### 2.3 Properties

We chose this family to ensure five properties, none of which depends on how well the model fits the world records. The first four come from domain knowledge; the fifth is for convenience:

1. **A different speed–endurance balance for every distance**. As *λ* increases, *E*_*λ*_ increases and *S*_*λ*_ falls (except at very short distances, see below). Over short distances, world records are thus held by speed specialists (high *S*, low *E*, a steep power law); over long distances, world records are held by endurance specialists (lower *S*, higher *E*, a flat power law).
2. **Smoothness**. The envelope has no kinks, for all distances down to zero and for any parameter values.
3. **No teleportation**. For both the envelope and the individual curves, the distance that can be covered in time *T* tends to zero as *T →* 0 (the velocity may tend to infinity as *D →* 0, which is harmless).
4. **No infinite endurance**. For both the envelope and the individual curves, the velocity tends to zero as the distance tends to infinity.
5. **Closed form**. The envelope and every individual power law are available in closed form, and the envelope is invariant to the units of time and distance (the speed parameter *S* is not).

The trade-off holds only for athletes who are fastest above about 22 m (with time in seconds). Below that distance, speed rises with endurance. The reversal ensures Properties 1 to 3 in our family (Appendix A).

## 3 Results

### 3.1 Data and models

We fit the models to the eight world records separately for each sex. As in Figure 1, we focus only on Olympic distances and additionally the half-marathon (ratified as of 9 September 2026). We do not include other distances (e.g., 1000 m or ultra-marathons) to avoid possible selection effects as these may not be as frequently raced (and often not on flat road courses), so their world records may be slower than they could be (Yinger, 2026). We also leave out the 100 m world record, since the standing start has a large effect on its average velocity (arguably, this could still be meaningfully affecting the 200 m record). We fit the following four models to the world records and evaluate their (in-sample) error.

- **Power-law envelope (ours):** the upper envelope of individual power laws proposed in Section 2.2.
- **IHC envelope**: the best-performing envelope model among those proposed by Yinger (2026).
- **Log2 envelope**: another envelope model proposed by Yinger (2026); included here because, like ours, it implies a power law for each world-record holder.
- **Power-law model** (Kennelly, 1906): a single power law fitted to the world records (Figure 1b); note that this model implies no curves for individual athletes.

The envelope models (i.e., the first three in the above list) also imply individual curves for every world-record holder: the ones that touch the envelope at the distance of the athlete’s world record. To assess these implied individual curves, we compare these to the athletes’ remaining personal records. These are their fastest velocities over each distance of at least 200 m, without the world-record race. Any race counts, whatever the venue (outdoor track, indoor track or road). We exclude ‘dominated’ personal records, i.e., those in which the athlete was slower than in another race over the same or a longer distance. The envelope models never see these data (out-of-sample). As a benchmark, we also fit power laws (Drake et al., 2024) to the non-dominated personal records of each world-record holder. To ensure that the fitted curve lies above all of these data, we use quantile regression (Appendix C). Appendix C gives the other choices we tried for these fits.

### 3.2 Fit to world records

Our envelope largely reproduces the bend in the world records and fits them well (Figure 3, Table 1). Its residuals are small but not without pattern (Appendix D, Figure 6b). We do not claim that it fits better than the IHC envelope: with four parameters against two, and only eight world records per sex, model-selection criteria cannot decide this (Appendix C, Table 3). The Log2 envelope fits the world records poorly (Table 1).

**Table 1:** Accuracy of models fitted to the world records only. Mean absolute relative error of predicted velocity [%] for the world records (in sample) and for the personal records (out of sample, excluding the world-record race). Bold: lowest in each column. Our envelope has the lowest errors, and its implied power laws predict personal records better than the curves implied by the other envelopes. The model in the last row implies no curves for individual athletes.

|  |  | Error [%] (world records) |  | Error [%] (personal records) |  |
| Model | Parameters | Women | Men | Women | Men |
|---|---|---|---|---|---|
| Power-law envelope (ours) | 4 | **1.4** | **1.1** | **2.6** | **3.1** |
| IHC envelope (Yinger, 2026) | 2 | 2.4 | 1.9 | 17.8 | 19.4 |
| Log2 envelope (Yinger, 2026) | 2 | 5.7 | 6.2 | 9.9 | 10.0 |
| Power-law model | 2 | 4.3 | 4.8 | – | – |

**Figure 3.**
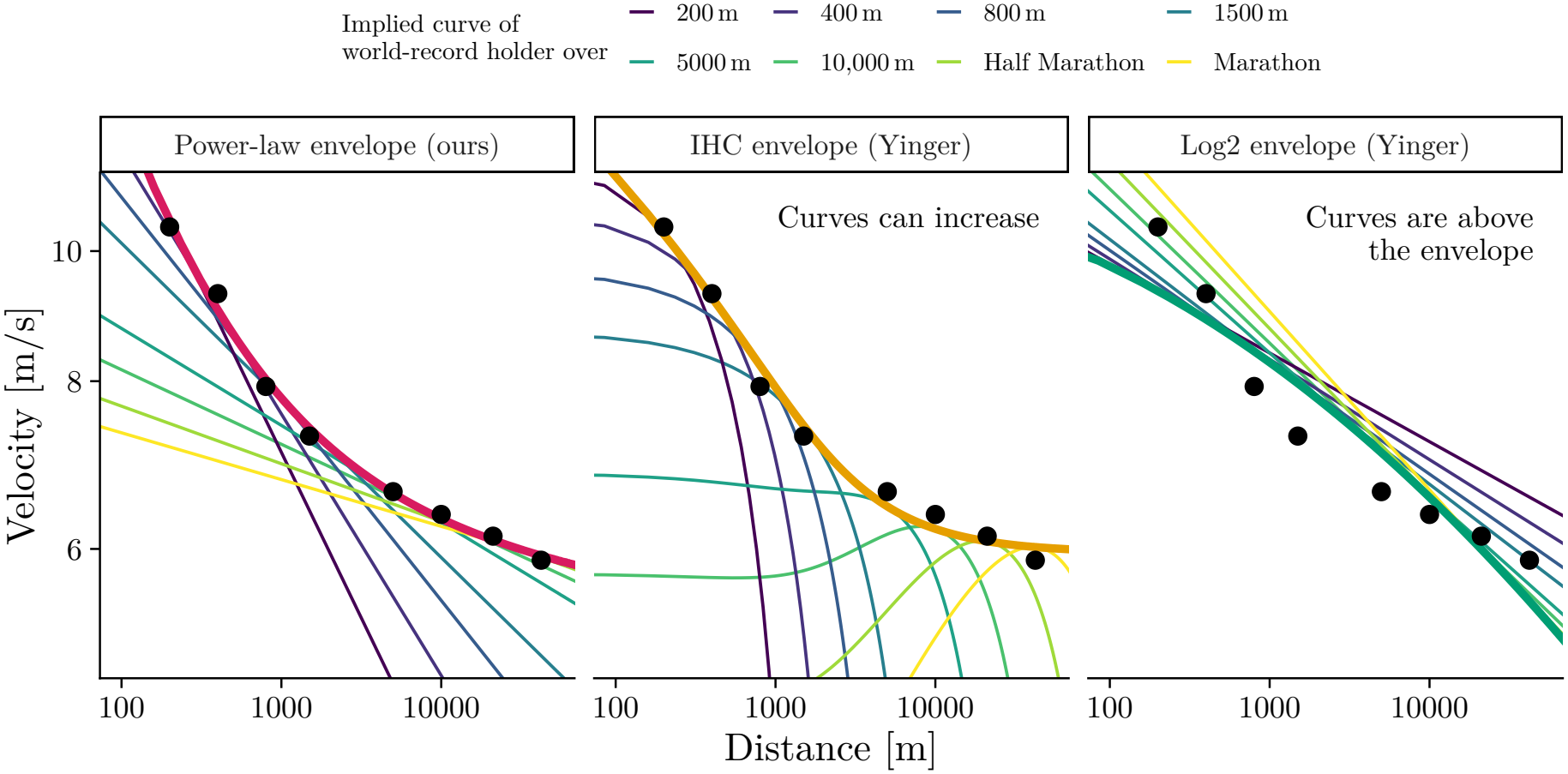
Envelope models (thick lines) fitted to men’s world records (black dots), with the implied curve of each world-record holder (thin lines). Our implied curves are decreasing power laws. The IHC envelope implies curves that can increase with distance. The Log2 envelope implies power laws above the envelope, hence above the world records. Women: Appendix D.

### 3.3 Out-of-sample prediction of personal records

The individual power-law models implied by our envelope model (which has only seen the world records) predict the remaining personal records much better than the curves implied by the IHC and Log2 envelopes (Table 1). They are less accurate than the benchmark power laws, which are fitted directly to these personal records (Table 2). As illustrated in Figures 3 and 4, the reason for this is that the individual curves implied by our envelope are decreasing power laws that run along the athletes’ own races. By contrast, the individual curves implied by the IHC envelope can increase with distance, which means that athletes could sustain a higher average velocity over a longer distance than over a shorter one. Specifically, individual curves can be increasing for world-record holders over distances longer than 3.33 times the unit in which distance is measured (Appendix B). Here, we fitted the IHC model with distance in miles as in Yinger (2026), so that world-record holders over distances longer than 3.33 miles (5.4 km) have individual curves that can be increasing. The curves implied by the Log2 envelope lie above the envelope, because it is a lower envelope of them, so they imply velocities that can far exceed world-record velocities over some distances (Appendix B).

**Table 2:** Benchmark power-law models fitted directly to the athletes’ races with different data and methods. Correlation: parameters implied by our envelope against those of the fitted power laws. Error: in-sample mean absolute relative error [%] on the personal records of Table 1; our envelope’s out-of-sample error is in Table 1. The conclusions about the envelope do not depend on these choices; the correlation does, and is highest for quantile regression on non-dominated personal records. Bold: main analysis.

|  |  | Correlation |  | Error [%] |  |
| Data used for the fit | Method | Endurance | Speed | Women | Men |
|---|---|---|---|---|---|
| **Non-dominated personal records (main analysis)** | **quantile** | **0.95** | **0.96** | **1.0** | **2.6** |
| Non-dominated personal records and world-record race | quantile | 0.94 | 0.96 | 1.0 | 2.8 |
| Non-dominated personal records | OLS | 0.90 | 0.91 | 1.0 | 2.4 |
| All personal records | quantile | 0.94 | 0.94 | 1.2 | 2.6 |
| All personal records | OLS | 0.88 | 0.90 | 1.0 | 2.6 |
| All races | quantile | 0.87 | 0.87 | 1.6 | 2.7 |
| All races | OLS | 0.91 | 0.92 | 4.7 | 3.6 |

**Table 3:** AIC and AICc of the models fitted to the world records. Bold: lowest in each column. With eight world records per sex, neither criterion is reliable.

|  |  | AIC |  | AICc |  |
| Model | Parameters | Women | Men | Women | Men |
|---|---|---|---|---|---|
| Power-law envelope (ours) | 4 | **−54.8** | **−59.3** | −24.8 | −29.3 |
| IHC envelope (Yinger, 2026) | 2 | −51.1 | −55.5 | **−45.1** | **−49.5** |
| Log2 envelope (Yinger, 2026) | 2 | −37.7 | −37.1 | −31.7 | −31.1 |
| Power-law model | 2 | −42.1 | −41.3 | −36.1 | −35.3 |

**Figure 4.**
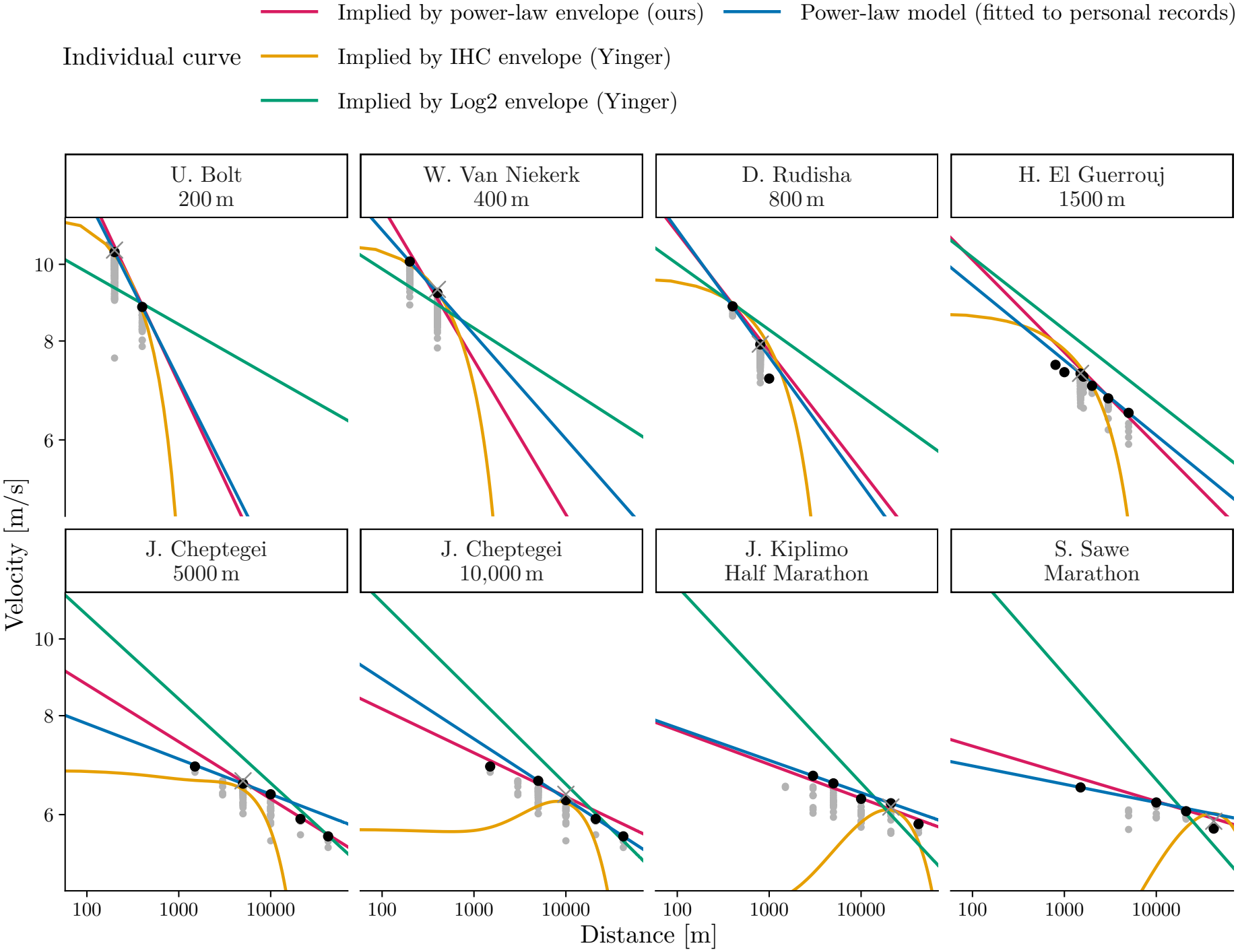
Races of each men’s world-record holder. Black dots: non-dominated personal records; grey dots: other races; grey crosses: the world-record race. Our implied power laws run along the races and agree with the fitted power laws. The IHC curves increase with distance for the three longest distances, and the Log2 curves lie above the races. Women: Appendix D.

### 3.4 Speed–endurance trade-off

Our power-law envelope implies a speed and an endurance parameter for every world-record holder. From the 200 m to the marathon holder, speed falls and endurance rises (Figure 5a). These parameters agree with those of power laws fitted to each world-record holder’s personal records (correlations of 0.95 and 0.96; Figure 5b).

**Figure 5.**
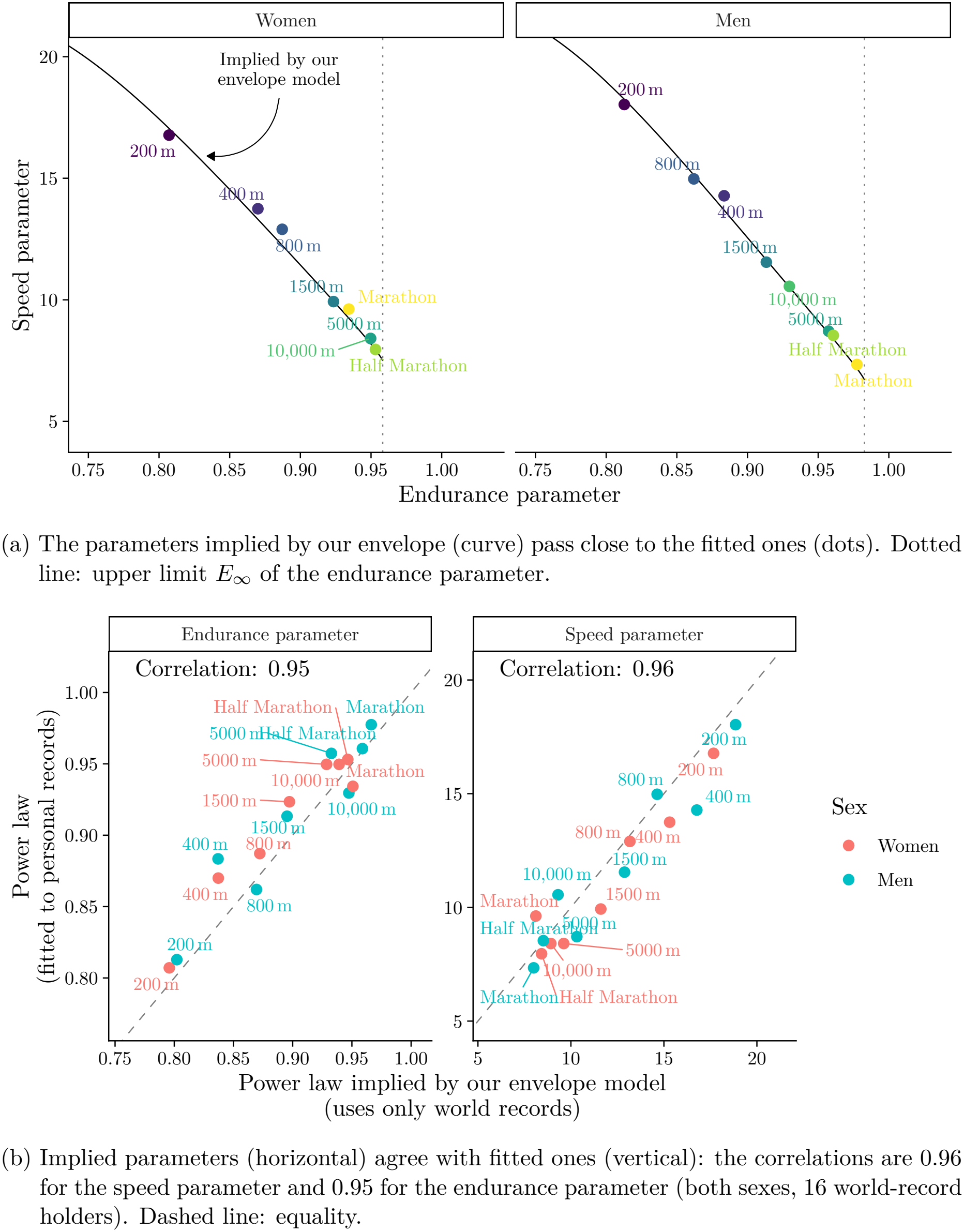
Agreement between the individual power laws implied by our envelope (fitted only to world records) and individual power laws fitted to the athletes’ personal records.

## 4 Discussion

### 4.1 Summary

We have shown that running world records from 200 m to the marathon are consistent with the idea that the distance–velocity relationships of the world-record holders can be described by power-law models. In particular, the model assumes a speed–endurance trade-off. The evidence for it is that the implied individual power laws agree with those fitted to the personal records, which the model never saw: world-record holders over short distances have a higher speed parameter and a lower endurance parameter than world-record holders over long distances. The model can infer and quantify this trade-off based on the world records alone.

### 4.2 Limitations

Some world-record holders have personal records available only over a small number of neighbouring distances, so that evaluation of the individual curves implied by the envelope models can be noisy. This has also forced us to assume that athletes’ individual curves are fixed over time, even though these curves likely change with training and detraining or if athletes move from shorter to longer distances during their careers. With more data, one could remove or downweight (Drake et al., 2025) an athlete’s personal records which were not set in temporal proximity to their world record.

### 4.3 Extensions

Our approach could be extended in other ways. Firstly, it could be tested on other endurance sports such as cycling, speed skating or swimming: Yinger (2026) already fits his envelope models to world records in the latter two. Secondly, the model could potentially borrow strength by jointly modelling the women’s and men’s records to alleviate the data sparsity. Finally, a Bayesian version of the model could be considered in order to integrate domain knowledge, e.g., about the speed and endurance parameters of the individual power-law models.

### 4.4 Implications for the debate about the critical-power paradigm

The critical-power paradigm in exercise physiology claims that runners have a “critical speed” threshold which, from the viewpoint of the paradigm, is important for pacing and race strategy selection (Craig et al., 2019). The paradigm’s proponents reject the power-law model because it implies that no such “critical-speed” threshold exists. Instead, they favour an alternative *hyperbolic* model under which the duration–velocity relationship is *V* (*T* ) = *D*^*′*^*/T* + CS for some *D*^*′*^ *>* 0, where CS *>* 0 is the critical-speed parameter (Jones and Vanhatalo, 2017).

And although studies have shown the opposite (Drake et al., 2024), the paradigm’s proponents maintain that the hyperbolic model offers a “*superior fit*” compared with the power-law model (Black et al., 2026). As key evidence for this claim, Black et al. (2026) present the fact that a single power-law model does not capture the shape of world records (Figure 1b).^1^ Our work shows that this argument does not hold up: individual power laws are consistent with the bend in world records once one accounts for a speed–endurance trade-off.

We also tried to construct an envelope model based on individual hyperbolas (with different *D*^*′*^ and CS parameters for each world-record holder). With the sparse parametrisations we tried, all individual curves collapsed to the same hyperbola, so that every world-record holder would have the same CS and *D*^*′*^ parameters. One athlete would then be able to set world records at all distances without specialising. A reason for this is that, under the hyperbolic model, the distance covered is a straight line in *T* : *D*(*T* ) = *D*^*′*^ + CS*T* . An envelope of such lines is convex in *T* . However, in the *T* –*D* plane, the world records used in this work (men’s and women’s) are strictly concave in *T* . Under the power-law model, *D*(*T* ) = *ST*^*E*^ is already strictly concave in *T*, so no such obstacle arises.

## Data and code availability

The world records and the races of the world-record holders are publicly available from World Athletics (`worldathletics.org`). Their terms of use prohibit redistribution, so we do not share the data. The code and instructions for collecting and processing the data are available at https://github.com/AxelFinke/world-records-and-power-laws.

## Declaration of generative AI use

The author developed the initial power-law envelope model. He used Claude (Anthropic; model Claude Sonnet 5.5) during the preparation of this article to assist with refining the parametrisation of this model, drafting and wording suggestions, reviewing the manuscript for errors and inconsistencies, checking calculations and claims against the code output, verifying cited sources, and writing and debugging the R code for the analyses, figures and tables, the data-processing code and the documentation of the code repository. All content and code were reviewed, edited, and approved by the author, who takes full responsibility for the accuracy and integrity of the manuscript and the code.

## A Our power-law envelope model

### A.1 Parameterisation

The speed and endurance parameters *S*_*λ*_ and *E*_*λ*_ of Section 2.3 are specified as follows. To define them, we start from two component power laws on log–log axes: a steep *speed component* 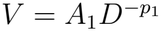 and a flat *endurance component* 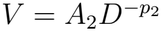, with *A*_1_, *A*_2_ *>* 0 and *p*_1_ *> p*_2_ *>* 0. The power law of the athlete with specialisation *λ* is the weighted geometric mean of the two components, with weights *w*_1_ = 1*/*(1+*λ*) and *w*_2_ = *λ/*(1+*λ*):

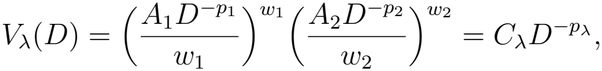

with *p*_*λ*_ = *w*_1_*p*_1_ + *w*_2_*p*_2_ and 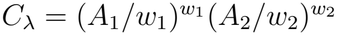. This is a power law (1) with

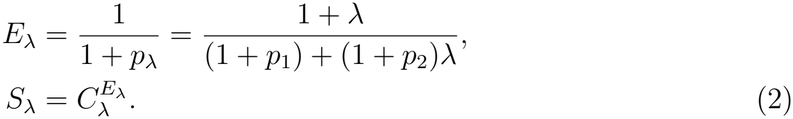

By the weighted inequality of arithmetic and geometric means

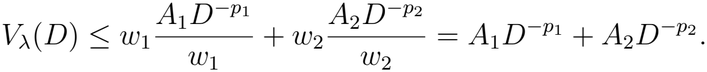

Equality holds if and only if 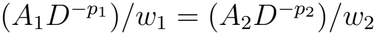, i.e., if and only if

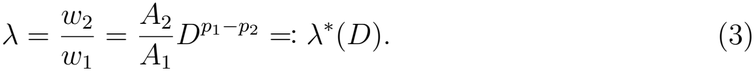

Thus, the world-record curve is the upper envelope

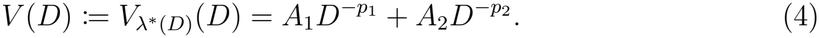

### A.2 Properties

We now verify the model properties mentioned in Section 2.2.

1. **A different speed–endurance balance for every distance**. The individual endurance parameter *E*_*λ*_ is strictly increasing in *λ∈* (0, *∞* ), and 0 *< E*_0_ *< E*_*λ*_ *< E*_*∞*_ *<* 1, with *E*_0_ := 1*/*(1 + *p*_1_) *>* 0 and *E*_*∞*_ := 1*/*(1 + *p*_2_) *<* 1. Thus, since the specialisation *λ*^*∗*^(*D*) is strictly increasing in *D*, each world-record holder has a different individual power law. In particular, the endurance parameter of the world-record holder over distance *D* increases in *D*. Likewise, the speed parameter decreases in *D* except for very short distances (see Section A.3 below).
2. **Smoothness**. By (4), the envelope is infinitely differentiable on (0, *∞*).
3. **No teleportation**. By (4), under the envelope, the distance that can be covered in time *T* is 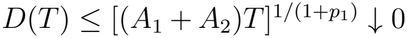 as *T↓* 0 (for *D*(*T* ) *≤* 1). For individual power laws, this is ensured since *E*_*λ*_ is bounded away from zero. Thus, for both the envelope and the individual curves, the distance that can be covered in time *T* tends to zero as *T →* 0.
4. **No infinite endurance**. For both the envelope and the individual curves, the velocity tends to zero as the distance tends to infinity because *p*_1_, *p*_2_ *>* 0 and *E*_*∞*_ *<* 1.
5. **Closed form**. By (4) and (3), the envelope and every individual power law are available in closed form. Changing the unit of distance, time or velocity rescales *A*_1_ and *A*_2_ and leaves *p*_1_ and *p*_2_ unchanged, so the envelope and the individual power laws do not depend on the units. The speed parameter does: with time measured in units of *c* seconds, *S*_*λ*_ becomes 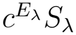, which changes how *S*_*λ*_ varies with *λ*.

### A.3 Monotone speed parameter is incompatible with the other requirements

The requirement that we want a different individual power-law model for every distance, and an envelope that is smooth for all distances down to *D↓* 0 without any restrictions on the parameters, and which avoids teleportation and infinite endurance, with as few parameters as possible, has one consequence in our family: the speed parameter *S* of the world-record holder over distance *D* cannot increase *all the way* as *D↓* 0. In our fits, the speed parameter *S* of the (hypothetical) world-record holder over distance *D* increases as *D* decreases (i.e., as the distance decreases) down to a distance of about 22 m for both women and men (peaking at about 22 m/s) if time is measured in seconds (this distance depends on the time unit). Below that, it declines to 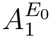 (17.4 m/s for women, 17.7 m/s for men) as *D↓* 0. This happens far below the shortest distance we fit (200 m); for all world-record distances, *E* increases and *S* decreases with the distance.

### A.4 Manifold of speed–endurance parameter pairs

The speed–endurance parameter pairs of world-record holders lie on the curve

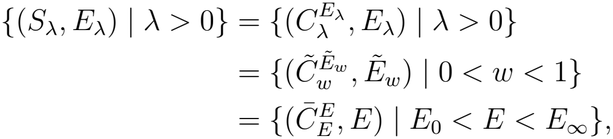

where the first identity uses (2); the second identity parametrises by *w* = *w*_1_ and writes 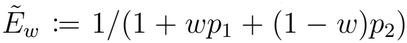and 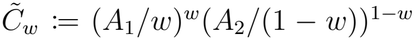 ; the last identity parametrises by the endurance parameter and writes 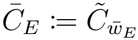, where

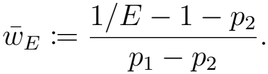

### A.5 Estimation

The four parameters (*A*_1_, *p*_1_, *A*_2_, *p*_2_) are estimated by least squares on the log-velocity of the world records; no solver is needed to evaluate the envelope or the implied power laws.

## B Other envelope models

### B.1 The IHC envelope implies non-monotone individual curves

The IHC model of Yinger (2026) assumes a family of individual distance–velocity curves

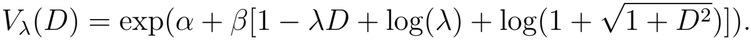

Solving [*∂/∂λ*] log(*V*_*λ*_(*D*)) = 0 gives *λ* = 1*/D* =: *λ*^*∗*^(*D*) and thus the envelope

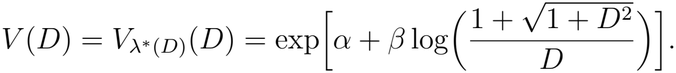

This is an upper envelope if *β >* 0 (for our data sets, the fitted values are *β* = 3.19 for women and 3.49 for men). Its fit depends on the unit in which distance is expressed; following Yinger (2026), we apply this model to distances in miles.

Furthermore, the implied distance–velocity relationship of the world-record holder over distance *D*_0_ *>* 0 is

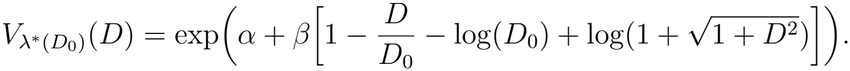

Its slope in *D* is *β*(*f* (*D*) *−* 1*/D*_0_) with 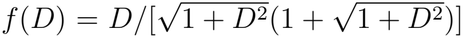. The function *f* then has its maximum, 0.300, at *D* = 1.27 miles. Hence, the individual curve can increase for any athlete holding the world record over a distance *D*_0_ *>* 3.33 miles (5.4 km). For instance, the implied individual curve of a marathon world-record holder increases between 123 m and 40 km. This is a defect of the model, not of the fit. This defect is not apparent from the individual curves shown in Yinger (2026, Figure 7) as these are fitted freely to each athlete’s races, not implied by the envelope.

### B.2 The Log2 envelope is a lower envelope

The Log2 envelope of Yinger (2026) assumes a family of individual power-law distance–velocity curves

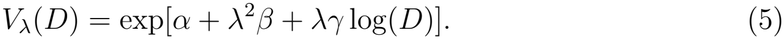

Solving [*∂/∂λ*] log(*V*_*λ*_(*D*)) = 0 gives *λ* = *−γ* log(*D*)*/*(2*β*) =: *λ*^*∗*^(*D*) and thus the envelope

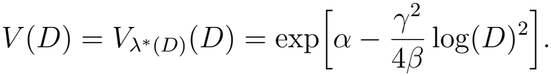

This is a lower envelope if *β >* 0 and an upper envelope if *β <* 0. Its fit depends on the unit in which distance is expressed. Yinger (2026) expressed distances in both miles and kilometres but did not fit this envelope to data. We use metres, which gives the best fit of the three units. However, in all three units, the fit gives *β >* 0. The Log2 envelope is therefore a lower envelope. Imposing the restriction *β <* 0 does not help because the fit then gives *γ* = 0 which implies that the envelope is a horizontal line, i.e., it predicts that world-record velocities are constant in the distance; this envelope also fits the world records badly.

We can turn the Log2 envelope into an upper envelope by replacing log(*D*) by (log(*D*)+ log(*δ*)) in (5), where *δ >* 0 is an additional parameter. Fitted to our world-record data, *δ* then lies beyond the marathon distance. The envelope is then convex, it fits the world records well, and its implied power laws are decreasing for all world-record distances shorter than *δ*. However, beyond *δ*, the envelope then *increases* with distance. It therefore predicts that the world record over 100 miles is faster than the marathon world record.

## C Additional details

### C.1 Choice of data and methods

As discussed in the main paper, we compared the individual distance–velocity curves implied by the envelope models to the world-record holders’ remaining non-dominated personal records. For our model, we also computed the correlation between the individual power laws implied by our model (which is fitted only to the world records) and benchmark individual power laws fitted directly to the athletes’ remaining personal records. These comparisons involved comparing and making a number of choices about data and methods which we detail here (and which were taken after seeing the results).

- We initially used athletes’ data from all their races rather than only their personal records. We then compared other choices and changed the main analysis to fitting to personal records. Finally, we also excluded dominated records. This is justified by the fact that the distance–velocity curves represent maximal performances – and any non-personal record or dominated performance could not have been maximal.
- We initially fitted the benchmark individual power laws by ordinary least squares (OLS). However, OLS curves are not upper bounds on the data, which again contradicts the idea that the distance–velocity curves represent maximal performances. We therefore changed the fit to a quantile regression with quantile *τ* = 1 to the athlete’s non-dominated personal records. This quantile regression ensures that the fitted curve lies above all remaining personal records.
- We also considered retaining the world-record race among each athlete’s personal records. By definition, this race would be non-dominated. However, we eventually excluded it to ensure that the evaluation on athletes’ personal records is truly out of sample. The only exception is the illustrative Figure 1a, whose curves are fitted to data which include the world-record race.
- We also considered the date-weighting from Drake et al. (2025), i.e., weighting each athlete’s race in proportion to the reciprocal temporal distance (in days) of its date to the date of their world-record race. However, the individual athletes’ data are so sparse that this would have reduced the effective number of personal records used for each athlete from four to about two (medians).

Table 2 reports all variants we tried and the correlations of the power-law parameters which they gave; it also shows the errors of the benchmark power-law models fitted directly to the athlete’s data. We note that conclusions about the envelope models do not depend on these choices.

Five world-record holders have non-dominated personal records over only two distances (women: 200 m, 400 m and half marathon; men: 200 m and 400 m), so that (under our main analysis) their fitted curves pass exactly through both points; for them the low in-sample error of the benchmark power-law models is thus partly mechanical.

### C.2 Model-selection criteria for the world records

Our envelope has a lower in-sample error on the world records than the IHC envelope (Table 1), but it has four parameters against two. Table 3 gives the Akaike information criterion (AIC) and its small-sample version, the corrected Akaike information criterion (AICc), of the four models, using the Gaussian likelihood of the log-velocity residuals with the error variance counted as a parameter. With eight world records per sex and residuals that are smooth in distance rather than independent, neither criterion is reliable. The comparison that matters is on the personal records, which no envelope model sees (Table 1).

### C.3 Power law and hyperbola fitted to world records over 800 m–10 km

Black et al. (2026) present the world records over 800 m, 1000 m, 1500 m, the mile, 3000 m, 5000 m and 10,000 m as showing the hyperbolic form. For these seven world records per sex, we fitted a single power law (least squares on the log-velocity) and a single hyperbola (least squares on the velocity, with the reciprocal of the duration as predictor). The power law fits better: the mean absolute relative error of the velocity is 1.0 % against 1.3 % for women, and 1.1 % against 1.2 % for men.

## D Additional figures

**Figure 6.**
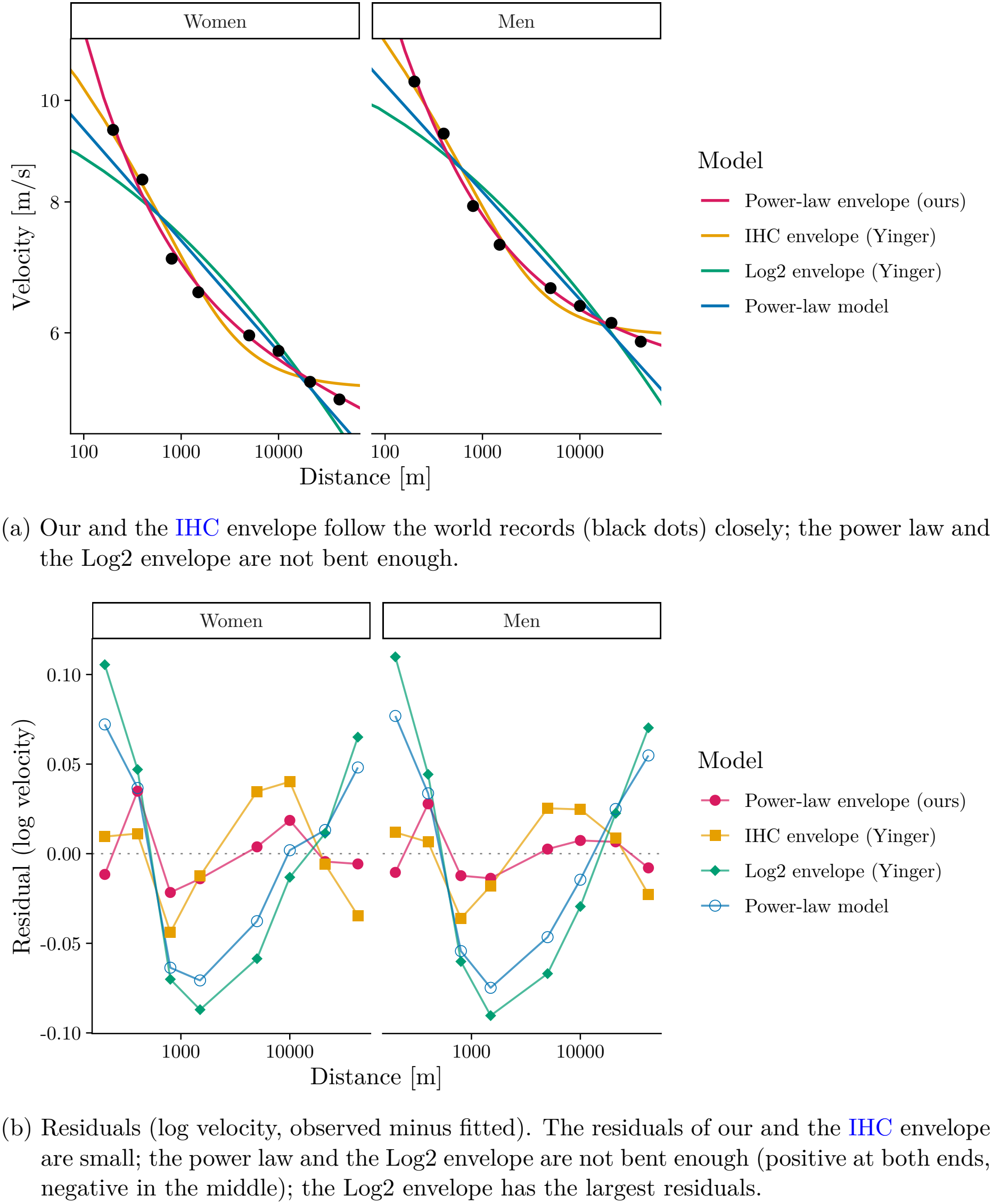
Fit of the four models to the world records of both sexes.

**Figure 7.**
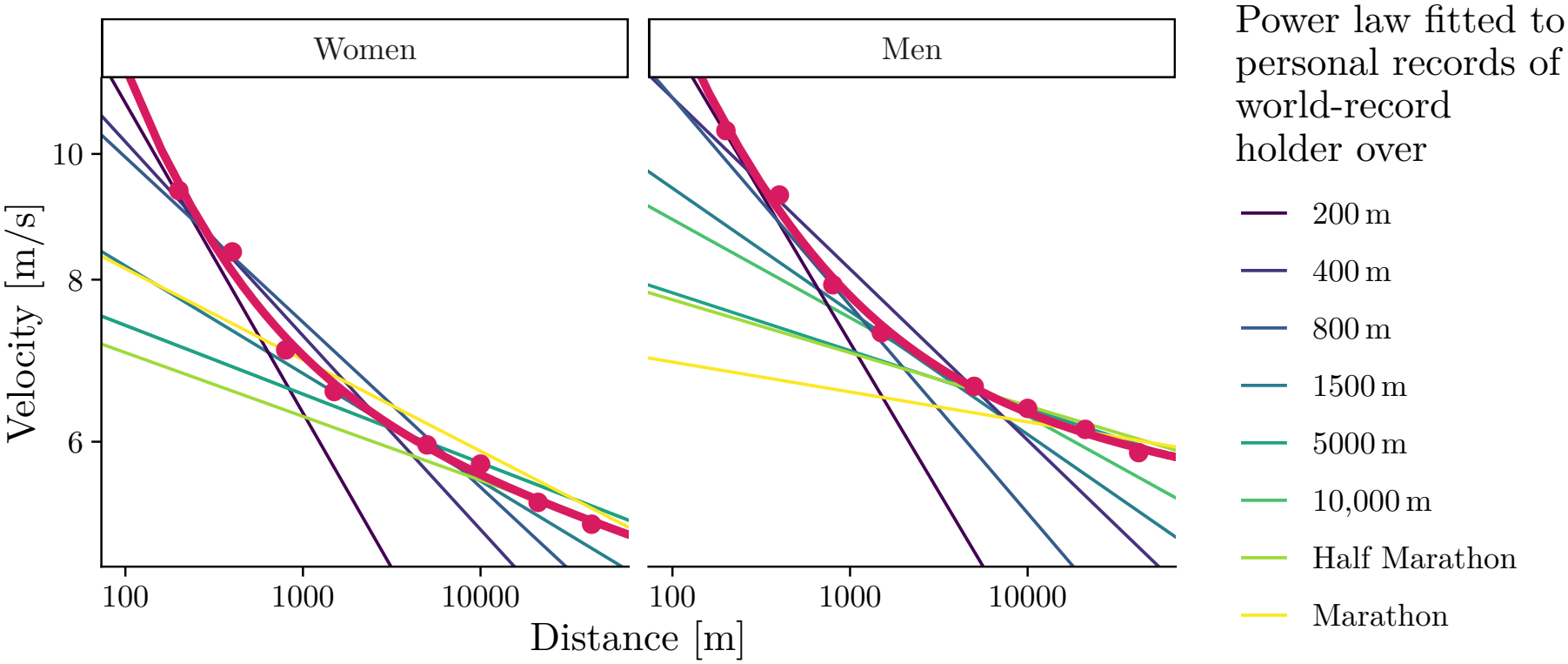
Power laws fitted to the personal records of each world-record holder, with our envelope (red) and the world records (dots). Power laws are steeper for shorter world records and flatter for longer ones.

**Figure 8.**
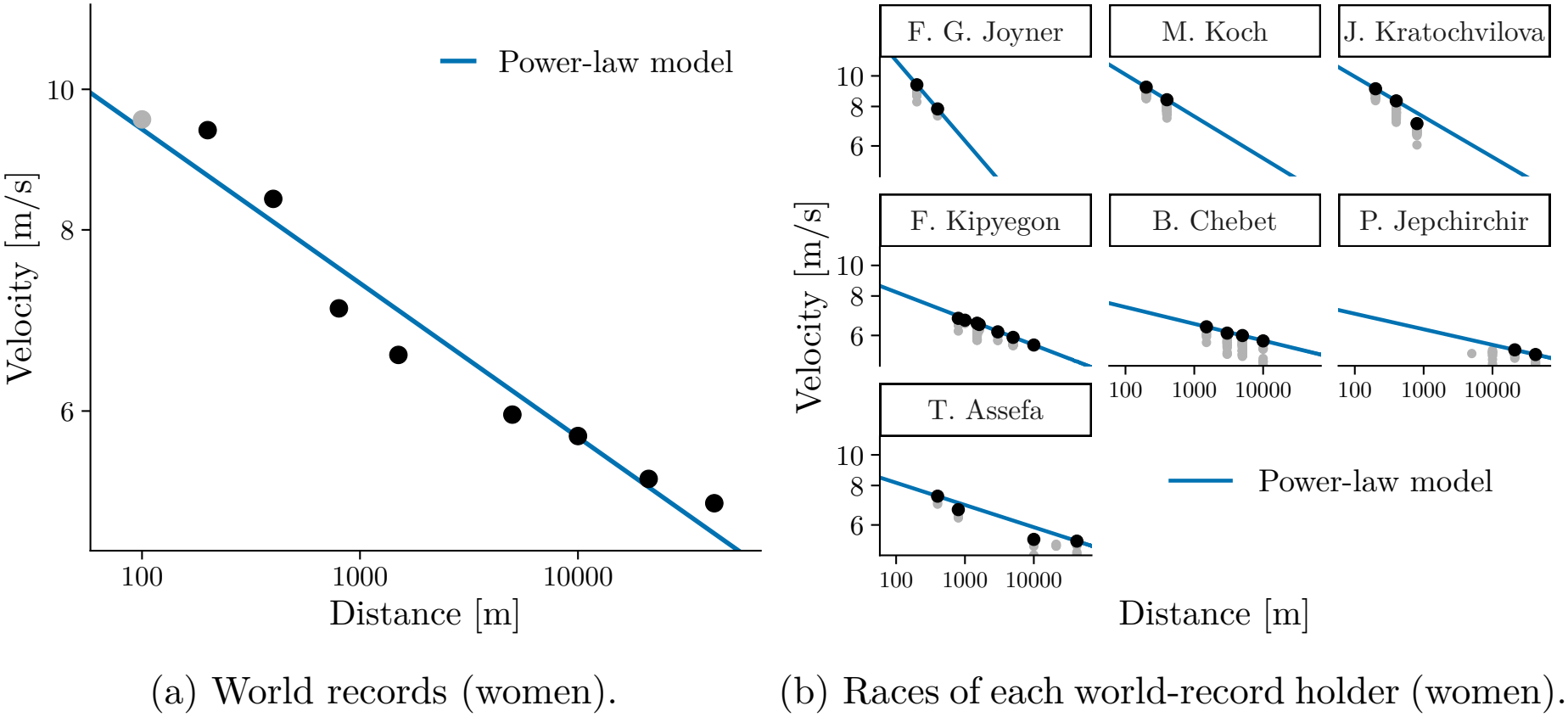
As Figure 1, for women.

**Figure 9.**
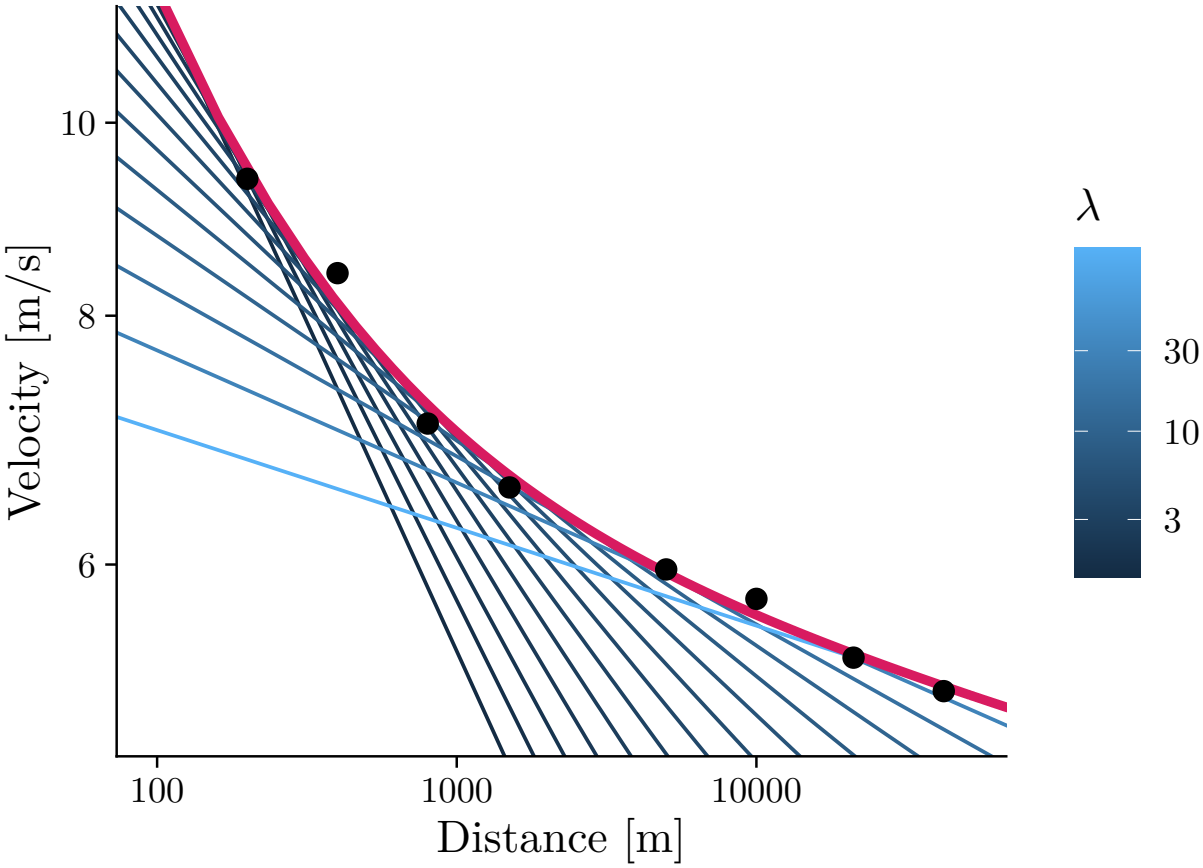
As Figure 2, for women.

**Figure 10.**
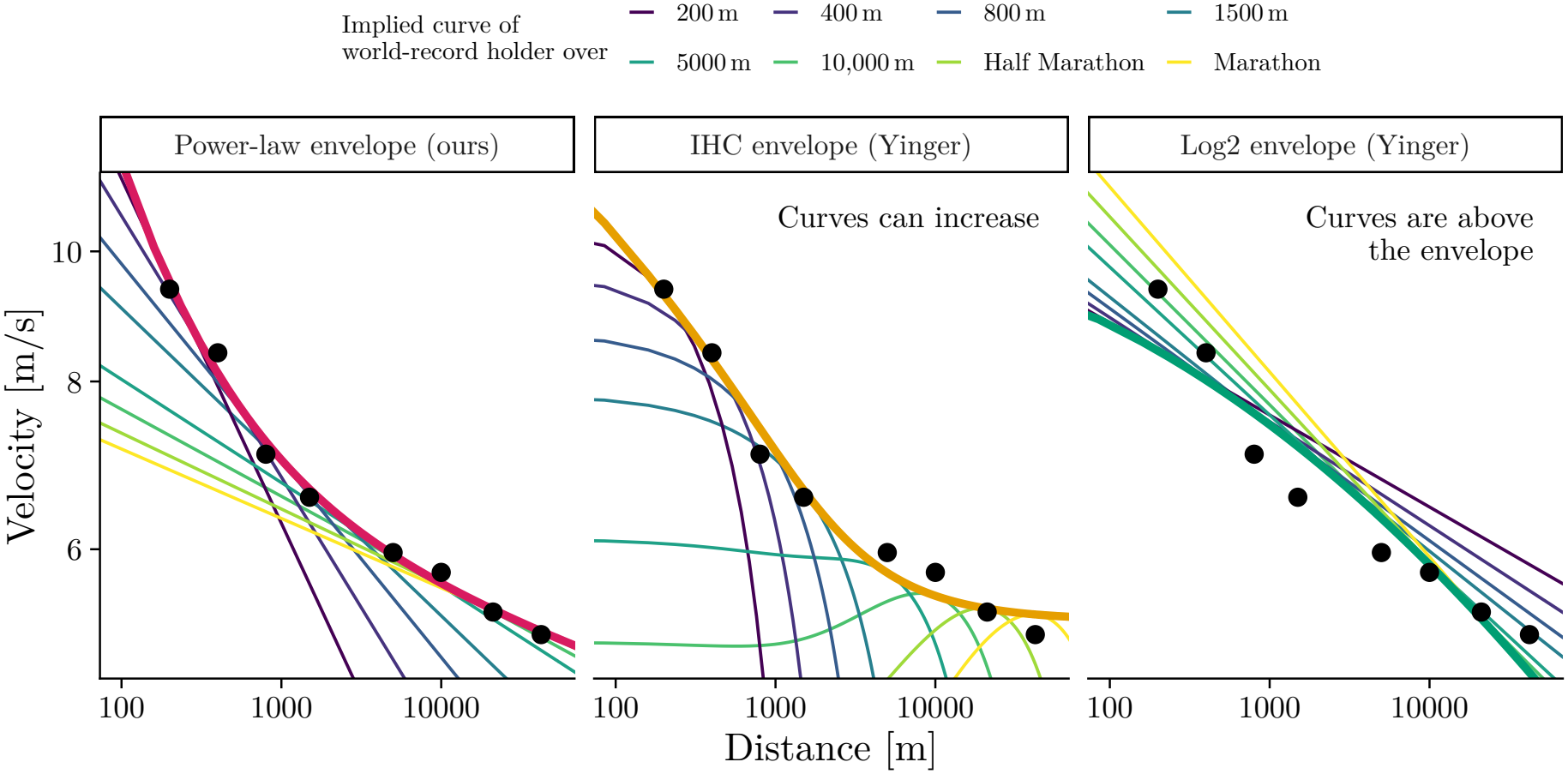
As Figure 3, for women.

**Figure 11.**
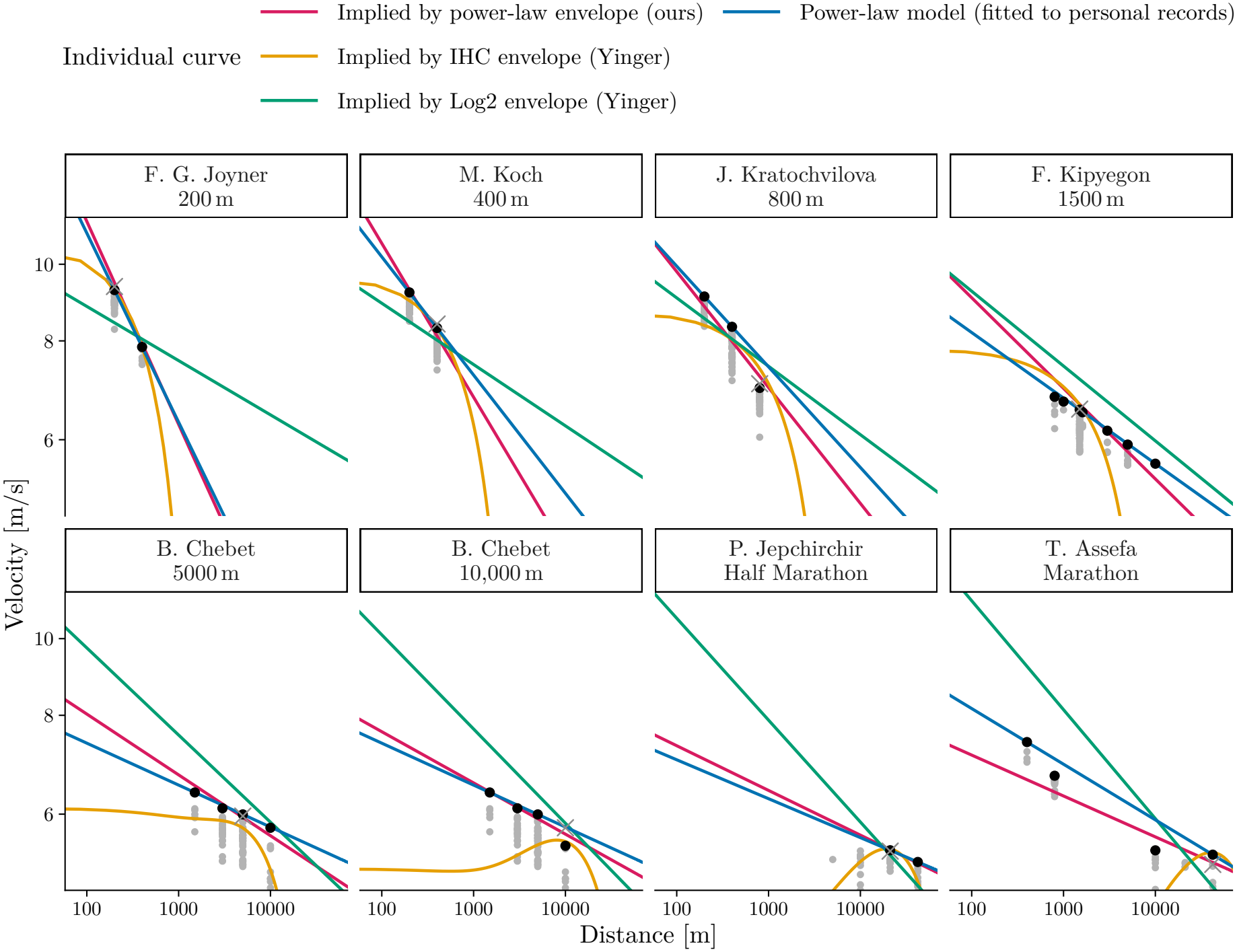
As Figure 4, for women.

## Footnotes

1 Notably, a single power law still fits world records better than the hyperbolic model over the range of distances (800 m–10 km) for which Black et al. (2026, Figure 1a) present the world records as showing the hyperbolic form (Appendix C.3).

